# Automated Landmark Detection on Rodent Skulls Using Photogrammetry and Deep Learning for Stereotactic Neurosurgery

**DOI:** 10.64898/2026.12.27.776937

**Authors:** Boreddy Sai Kiran Reddy, Tim C. Lei

## Abstract

Accurate identification of Bregma and Lambda provides an anatomical reference for rodent stereotactic procedures. This paper presents a computational pipeline that combines smartphone photogrammetry, standardized dorsal projections, and deep learning to localize these landmarks. Textured skull meshes are reconstructed from multi view photographs, sampled into colored point clouds, and projected orthographically for annotation and inference. A U Net with an ImageNet pretrained ResNet 18 encoder predicts landmark heatmaps. Training on a small dataset combines Gaussian heatmap regression, differentiable coordinate supervision, entropy regularization, and geometric and appearance augmentation. Predicted image coordinates can be mapped back to the sampled skull surface. The available held out results report mean localization errors of 0.0188 mm for Lambda and 0.0326 mm for Bregma, with an overall mean of approximately 0.026 mm and a maximum of 0.0580 mm. These results describe agreement with manually annotated reference landmarks on reconstructed skull images. The limited evaluation and controlled image preparation restrict conclusions about broader anatomical variation and performance during surgery. The pipeline provides a basis for further evaluation of automated landmark localization within stereotactic workflows.

## I. Introduction

Rodent stereotactic procedures use cranial reference landmarks to position instruments relative to a brain atlas. Bregma is identified at the intersection of the coronal and sagittal sutures, while Lambda is identified at the sagittal and lambdoid sutures. These landmarks support coordinate registration and skull alignment for procedures such as intracranial injection and electrode placement [1]. Their identification is therefore an important step in the experimental workflow.

Manual localization depends on the visibility of the sutures and the operator’s interpretation of their intersection. Variations in image viewpoint, illumination, and skull morphology complicate consistent annotation. A computational approach must address both the representation of the skull surface and the localization of landmarks within that representation. Supervised learning also retains a dependence on the manual annotations used as reference labels.

Photogrammetry offers a way to reconstruct a textured surface from overlapping photographs. Structure from motion and multi view reconstruction provide geometric information that can be used to standardize the view presented to a detection model [2], [3]. Rather than training directly on a three dimensional representation, the present approach uses dorsal orthographic images generated from reconstructed skulls. This permits the use of established two dimensional convolutional architectures while preserving a correspondence between image locations and sampled surface points.

The work combines a textured mesh preprocessing pipeline, an interactive landmark annotation tool, and a heatmap based neural network. The computational objective is to predict Bregma and Lambda on standardized skull projections and map those predictions to the reconstructed surface. The evaluation concerns landmark localization; it does not measure injection placement or other surgical outcomes.

## II. Related Work

Convolutional networks have been applied to medical image classification, detection, segmentation, and registration [4]. A related biomedical application by Lei and colleagues combined microfluidic culture with AI based imaging to quantify *Trichomonas vaginalis* attachment and drug response [5]. That application provides context for automated image quantification in biological experiments; it does not evaluate cranial landmark localization.

For skull landmark detection, Zhou and colleagues used a two stage framework to identify Bregma and Lambda in rodent images [6]. Their detector combined Faster R CNN region proposals [7] with a fully convolutional network for spatial prediction [8]. The present work instead uses a standardized dorsal projection derived from a reconstructed surface. The published systems were evaluated on different data, so their numerical errors do not provide a controlled performance comparison.

Spatial prediction architectures also include stacked hourglass networks, which combine information across scales for pose estimation [9]. Transfer learning offers a way to initialize image models using features learned on another task, although feature transferability depends on the source and target domains [10]. Image augmentation studies examine geometric and appearance transformations as approaches to increasing training variation [11], [12]. These studies motivate the learning strategy used here without establishing its effectiveness on additional skull specimens.

## III. Methodology

### A. Image Acquisition and Reconstruction

Multi view photographs were supplied by collaborators at Anschutz Medical Campus. The acquisition protocol used an iPhone 13 Pro and approximately 30 to 40 photographs per skull. Images were acquired around the specimen at angular intervals of approximately 10 to 15 degrees, with 60 to 80% overlap between consecutive views. The skull was placed on a flat surface with a visible calibration grid. Natural and diffuse supplemental lighting were used to reduce harsh shadows, and ISO was kept below 400. Multiple views covered the dorsal region containing the landmarks.

Meshroom [3] was used to reconstruct textured skull meshes. The workflow included feature extraction and matching, camera pose estimation, dense reconstruction, mesh generation, and texture mapping. SIFT features were used for local feature extraction and matching. These features were introduced for matching local image structures across changes in scale and orientation [13]. The output consisted of an OBJ mesh and associated texture data. Reconstruction required approximately 10 to 60 minutes per skull, depending on the image set and computer. Fig. 1 shows a reconstructed surface and its mesh representation.

**Fig. 1.**
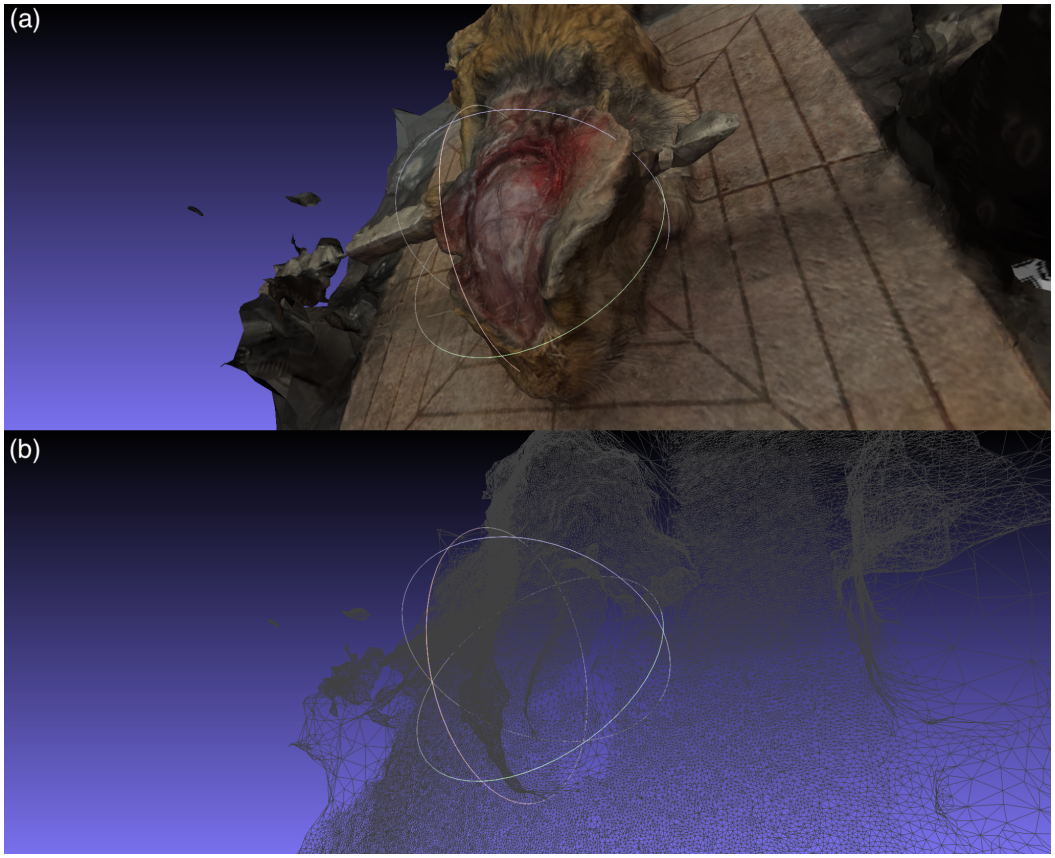
Reconstructed skull surface: (a) textured mesh and (b) mesh representation.

### B. Surface Sampling and Orthographic Projection

Reconstructed meshes were aligned to a canonical coordinate frame. The dorsal surface was parallel to the *XZ* plane, with the *X* axis oriented anterior to posterior, the *Y* axis directed dorsally, and the *Z* axis running left to right. This alignment provided a consistent direction for dorsal projection.

Each mesh was sampled into a colored point cloud using area weighted random sampling. Triangles were selected with probability proportional to their area, and points were generated within the selected triangles using barycentric coordinates. Texture colors were obtained by interpolation of the corresponding UV coordinates. A total of 150,000 surface points was sampled per mesh, with sampling seed 12345.

Orthographic projection along the *Y* axis maps a surface point (*x, y, z*) to (*x, z*). The coordinates were normalized as

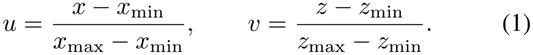

The image coordinates were then obtained using

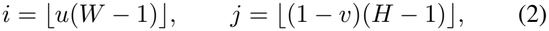

where *W* and *H* denote the image width and height. Images of 1200 × 1200 pixels were used for annotation and 512 × 512 pixels for network input.

The point cloud was rendered using colored splats with a radius of two pixels. Colors were averaged where splats overlapped. The resulting dorsal projection retained texture information used to identify the suture intersections. The correspondence between projected points and their three dimensional coordinates was retained for subsequent landmark mapping.

### C. Interactive Annotation and Surface Mapping

A Python annotation interface implemented with Matplotlib displayed the high resolution projection and supported zooming, panning, undo, and reset. The operator selected Bregma and Lambda at the relevant suture intersections. Magnification of approximately 400 to 800% was used to inspect local detail. Selected points were displayed with colored markers, with cyan representing Lambda and yellow representing Bregma.

For a selected image location (*i*_*c*_, *j*_*c*_), the corresponding surface point was found by nearest neighbor search in projected image space:

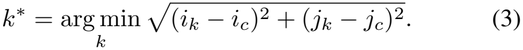

The three dimensional location of point *k*^*\**^ was returned as the mapped landmark. Annotations were exported as JSON and NumPy coordinates, annotated images, and a landmark colored PLY point cloud. Open3D was used to inspect the mapped landmarks on the surface. Fig. 2 illustrates the annotation and mapping outputs.

**Fig. 2.**
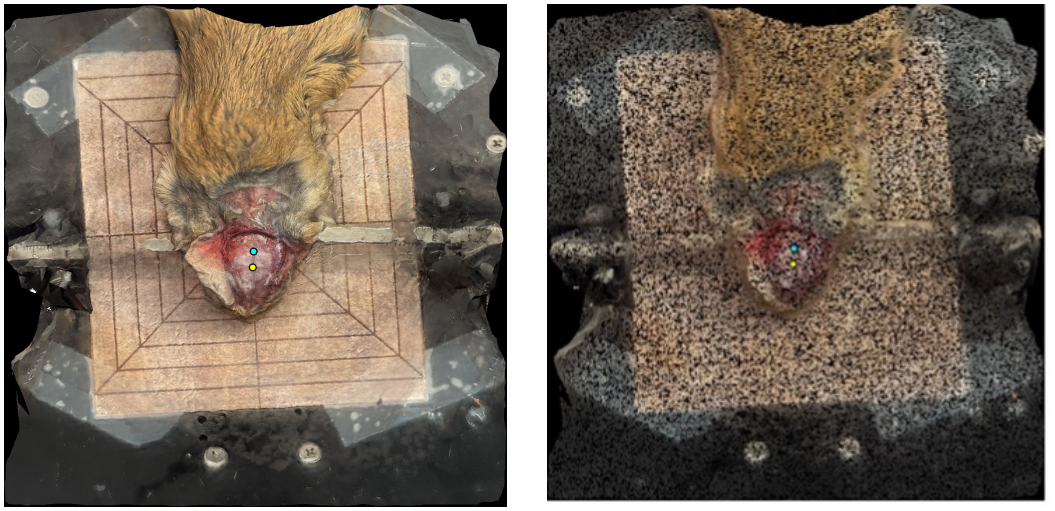
Manual landmark annotation on a dorsal projection (left) and corresponding points displayed on the sampled surface (right). Lambda is cyan and Bregma is yellow.

### D. Data Preparation and Augmentation

The model was developed using a small dataset of labeled rodent skulls. The preparation procedure used an 80/20 training and test split with random seed 13. Held out images underwent resizing and padding without the random training transformations.

Training augmentation was implemented with Albumentations [14], with landmark coordinates transformed together with the images. Geometric augmentation included scaling by up to ±10%, rotation by up to ±15^*°*^, shear by up to ±4^*°*^, translation by up to ±6%, and horizontal reflection with probability 0.5. Appearance augmentation included brightness and contrast changes of up to ±25%, jitter in hue, saturation, and value, gamma adjustment between 0.8 and 1.2, Gaussian noise, motion and Gaussian blur, and coarse dropout. These transformations increased the variation presented during training without adding independent specimens.

Each input was an RGB image of size 3 × 512 × 512. Two target heatmaps represented Bregma and Lambda. For a landmark annotated at (*i*_*t*_, *j*_*t*_), the target was

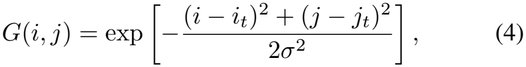

with *σ* = 12 pixels. This representation supplied a spatially distributed target around each reference location.

### E. Network Architecture and Training Objective

The network used a U Net encoder and decoder architecture [15] with a ResNet 18 encoder [16] pretrained on ImageNet [17]. Skip connections transferred spatial features from encoder stages to the decoder. The output consisted of two full resolution landmark heatmaps. The implementation used Segmentation Models PyTorch [18].

The training objective combined heatmap error, coordinate error, and entropy regularization. The heatmap component weighted Bregma more heavily than Lambda:

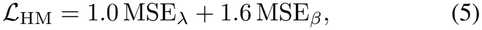

where *λ* denotes Lambda and *β* denotes Bregma, and each mean squared error was evaluated between the predicted and Gaussian target heatmaps.

For coordinate supervision, a differentiable spatial to numerical transform (DSNT) [19] converted a predicted heatmap *A* into a normalized spatial distribution:

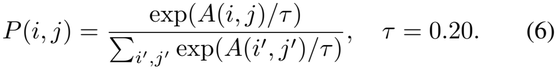

Expected normalized image coordinates were computed as

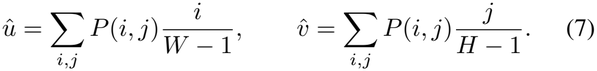

A Smooth L1 loss, ℒ_coord_, compared these coordinates with normalized reference coordinates. The entropy component was

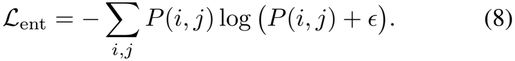

The combined objective was

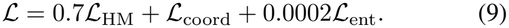

Training used AdamW [20] for 80 epochs with batch size four. The initial learning rate was 10^*−*3^ and followed cosine annealing toward 10^*−*4^. Gradient norms were clipped at 1.0, and PyTorch automatic mixed precision was used. The training and initialization seed was 13. Training required approximately two to three hours on an NVIDIA RTX 2080 Ti.

### F. Inference and Evaluation

Inference used horizontal flip test time augmentation. Heatmaps from the original image and the reflected image were combined after reversing the reflected prediction:

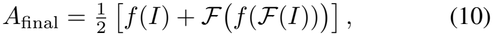

where *f* denotes the network and ℱ denotes horizontal reflection. The location of the maximum value in each averaged heatmap was selected as the predicted image coordinate. Thus, differentiable expected coordinates were used for training supervision, while argmax was used for inference. Predicted points could subsequently be mapped to the sampled surface using the annotation correspondence.

The evaluation procedure described image plane Euclidean error, percentage of correct keypoints (PCK), and spatial Euclidean error. Image plane error was defined as

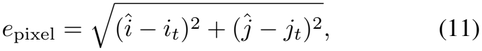

and spatial error for mapped points as

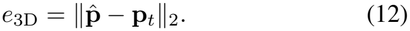

PCK thresholds of 4, 8, and 12 pixels were specified in the evaluation procedure. Numerical PCK outcomes are not included in this analysis; the results presented below are landmark distance errors in millimeters.

## IV. Results

Table I summarizes localization errors for the test samples with available measurements. Aggregate values in this section refer to these entries. Lambda errors ranged from 0.0115 to 0.0247 mm, with a mean of 0.0188 mm. Bregma errors ranged from 0.0181 to 0.0580 mm, with a mean of 0.0326 mm. The overall mean across the reported landmark results was approximately 0.026 mm.

**Table I.** Available Test Results: Landmark Localization Error.

| Sample | Lambda (mm) | Bregma (mm) |
|---|---|---|
| 4_2 | 0.0115 | 0.0181 |
| 5_14 | 0.0203 | 0.0580 |
| 5_12 | 0.0247 | 0.0218 |
| Mean | 0.0188 | 0.0326 |

The largest error was 0.0580 mm for Bregma on sample 5_14. The remaining entries were below 0.03 mm. Sample 4_2 had the lowest error for both landmarks. Within the available results, Lambda had a smaller mean error and a narrower error range than Bregma. Fig. 3 shows the distribution of localization errors.

**Fig. 3.**
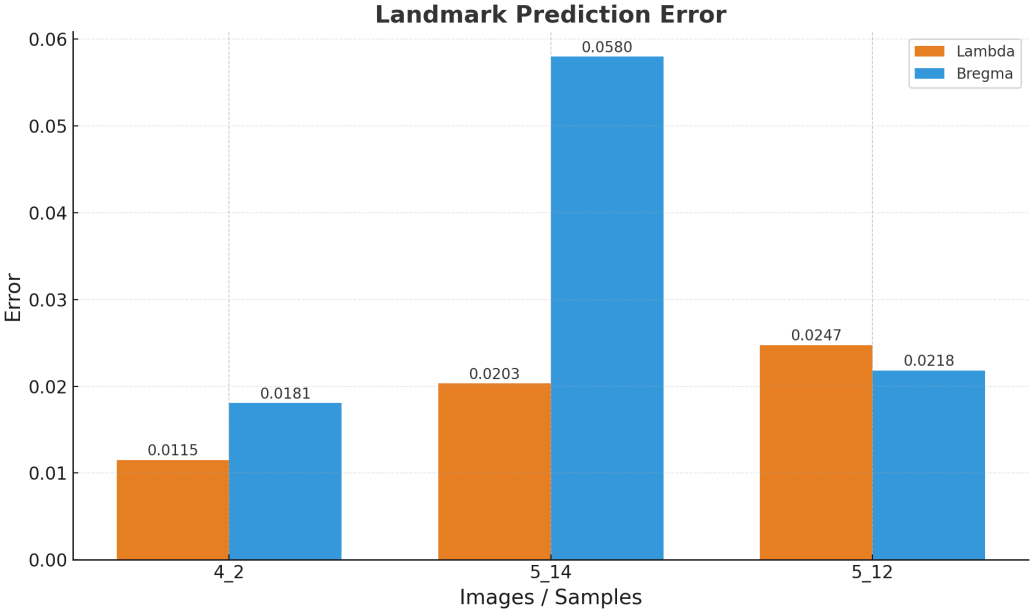
Per sample errors for Lambda (orange) and Bregma (blue). Euclidean localization errors are expressed in millimeters.

Fig. 4 shows the prediction overlay for sample 5_12. It provides a qualitative illustration of the landmark output on the dorsal image. Such an overlay complements the reported distances but does not independently establish physical calibration accuracy or surgical targeting accuracy.

**Fig. 4.**
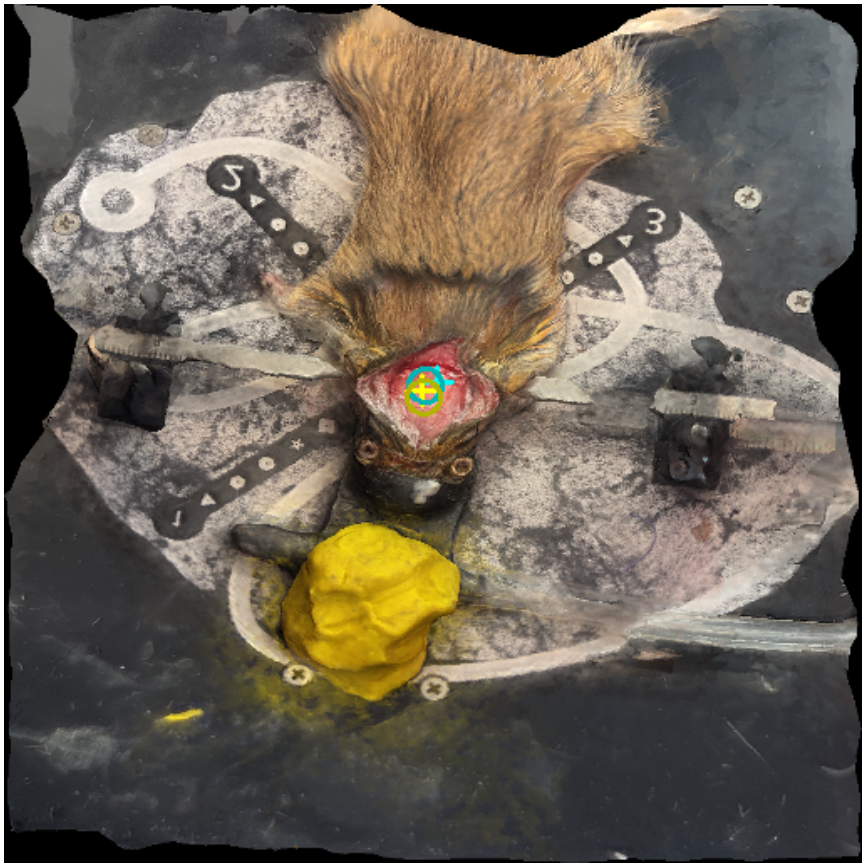
Predicted landmark overlay for sample 5_12. Bregma is yellow and Lambda is cyan.

The implementation produced image coordinates, surface coordinates, and visual annotation outputs. Processing required approximately 5 to 10 minutes per skull for annotation and 1 to 2 seconds for CPU inference, in addition to reconstruction time. These timings characterize this implementation and were not obtained from a controlled hardware benchmark.

## V. Discussion

The available results show close agreement between the model predictions and manually annotated reference points on standardized projections. The pipeline links three operations that are often treated separately: reconstruction of a textured skull surface, image based landmark localization, and mapping of image coordinates to surface coordinates. The orthographic representation permits a two dimensional model to operate on a consistent view while retaining a route back to the reconstructed geometry.

Transfer learning and augmentation were used to train with limited labeled data. The loss function supplied both dense heatmap supervision and direct coordinate supervision. However, the evaluation does not include ablation experiments separating the contributions of the encoder, augmentation, DSNT, entropy regularization, or test time reflection. Their individual effects cannot be quantified from the reported results. Similarly, the study does not provide a same dataset comparison with manual operators or alternative landmark detectors.

The reported millimeter errors should be interpreted as landmark agreement within the described processing workflow. Reference labels were manually assigned, and the study does not report an independent inter annotator assessment. Agreement with these labels does not demonstrate removal of annotation variability. Although a calibration grid was included during acquisition, a complete calibration and uncertainty analysis for individual specimens is not included in this evaluation. The precision of reconstruction, projection, annotation, and nearest neighbor mapping therefore remains relevant when interpreting these values.

The small dataset and limited available test results restrict generalization. The evaluation used preprocessed dorsal projections and did not establish performance across laboratories, strains, ages, or surgical imaging conditions. Augmentation included simulated appearance changes and occlusion, but this is not equivalent to validation on independent images with blood, variable lighting, or obscured sutures. No numerical PCK outcomes, repeated split estimates, or confidence intervals are included in this evaluation.

The preprocessing pipeline also adds reconstruction time before inference. Direct point cloud networks such as PointNet [21] provide an alternative representation for future investigation; no such model was evaluated in this study. Projection reduces the geometric information available to the neural network, and nearest neighbor mapping returns a sampled surface point rather than a continuous surface estimate. The current implementation is limited to Bregma and Lambda. Future work includes expanding the dataset, adding cranial landmarks, and evaluating integration with motorized stereotactic systems. These remain future directions rather than demonstrated capabilities.

## VI. Conclusion

A computational pipeline was developed for Bregma and Lambda localization using smartphone photogrammetry, dorsal orthographic projections, and a U Net with a pretrained ResNet 18 encoder. The workflow includes interactive annotation, augmented heatmap training, and mapping of predicted image locations to the sampled skull surface. The available test results report an overall mean landmark error of approximately 0.026 mm and a maximum of 0.0580 mm. These findings support further study of the approach on standardized skull images. Larger independent evaluations, explicit calibration checks, and assessment in surgical workflows are needed before conclusions can be drawn about practical stereotactic targeting performance.

## Notes

### Competing Interest Statement

The authors have declared no competing interest.

### Funding

- National Institute of Neurological Disorders and Stroke: R41 NS119079

